# Fluorescence-Activated Sorting of Native Human Nucleoli

**DOI:** 10.64898/2026.12.16.774139

**Authors:** Daniel Constantin, Iman Rostami, Thorsten Schaefer

## Abstract

The nucleolus is a dynamic, membraneless nuclear structure central to ribosome biogenesis, RNA processing, and stress sensing, yet much of its biology remains poorly understood. While formaldehyde-fixed nucleoli from *Arabidopsis thaliana* can be sorted by FACS (a method termed FANoS), no comparable technology is available for mammalian cells yet. Building on this foundation, we here describe mammalian native FANoS (mn-FANoS), a method that uses fluorescence-activated sorting to map the nucleolar proteome in a sample of interest. When applying mn-FANoS to human breast cancer (BC)-derived MCF-7 cells, we identified numerous factors not previously linked to the nucleolus. Three of them (SPATS2, BUD13, and Caspase 14) were validated by Western blotting and confocal microscopy, and correlate with disease outcome in BC. Using the well-established nucleolar modifier actinomycin D for a proof of concept, mn-FANoS also enabled the quantification of nucleolar protein dynamics. Given this flexible applicability in mapping approaches and functional analyses, we anticipate mn-FANoS to become a useful tool for the investigation of mammalian nucleoli.

**Motivation:** The nucleolus is a specialized nuclear substructure not delineated by a membrane and, consequently, dynamic in both shape and composition. Attempts to map the nucleolus are correspondingly difficult, and a FACS-based approach to investigate nucleoli from mammalian cells is still missing. We therefore sought to develop a robust, cost-effective method to analyze mammalian nucleoli under native conditions. This approach, which we refer to as mn-FANoS, uses fluorescence-labeled nucleophosmin (NPM1) to enrich nucleoli, map their proteome by mass spectrometry, and study their compositional dynamics.

**Highlights:**

- mn-FANoS is a FACS-based approach to isolate native mammalian nucleoli.
- Combined with mass spectrometry, it expands the nucleolar interactome.
- Complemented with confocal microscopy, it informs of nucleolar protein dynamics.

**Graphical Abstract:** 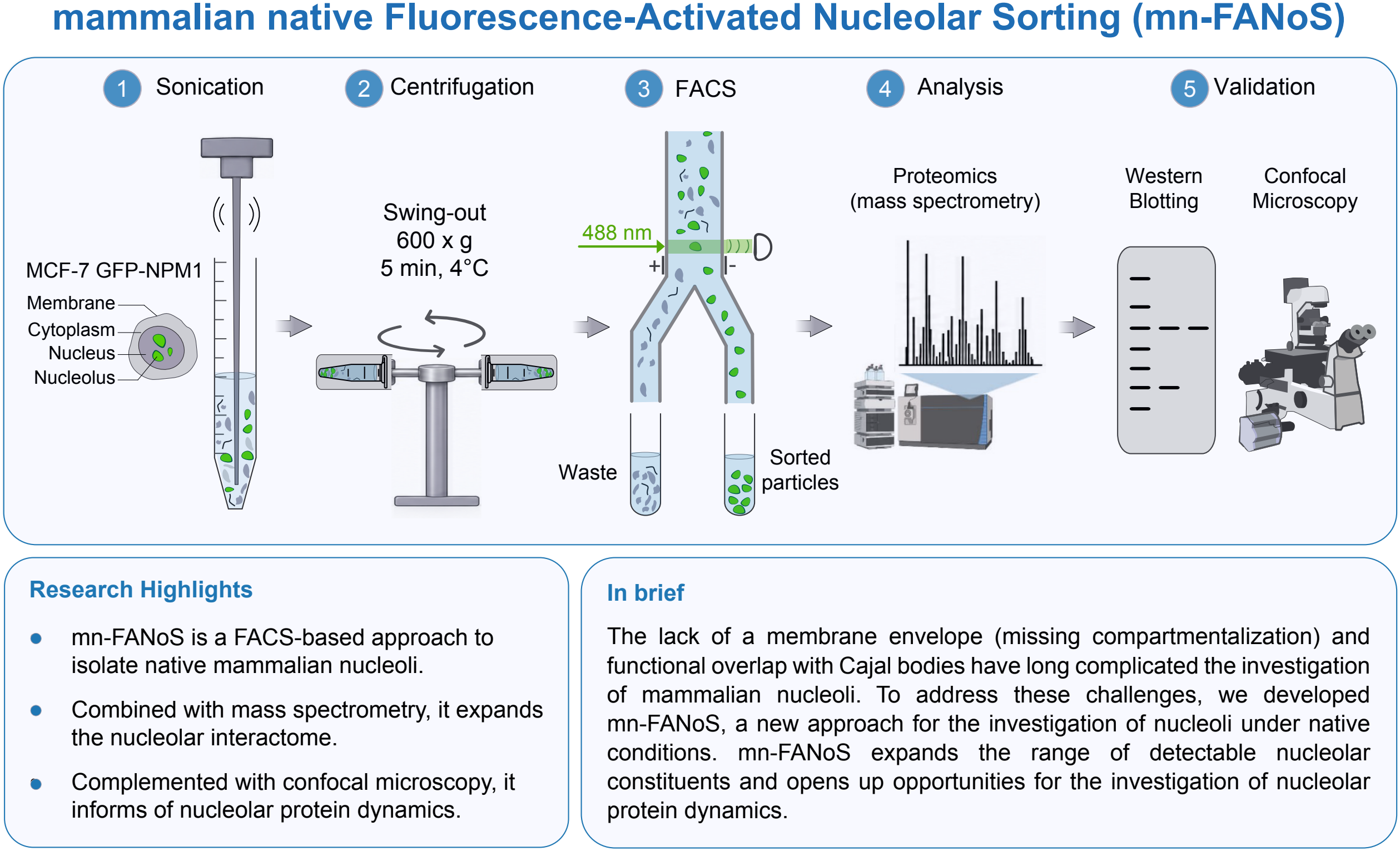

## Introduction

Due to its size (several µm, depending on cell type) and refractive properties (a natural phase contrast against the nucleoplasm), the nucleolus was one of the first subcellular structures to be identified [1]. It marks the origin of eukaryotic ribosome biogenesis, i.e., the sites where ribosomal RNA (rRNA) is transcribed and initially processed, modified, folded, and decorated with proteins to form early ribosomal precursor particles [2–4]. This functionality is best illustrated by the fact that chemical inhibition of RNA polymerase I, the enzyme that synthesizes the major part of rRNA, leads to structural disintegration of the nucleolus [5].

However, it is becoming increasingly clear that the nucleolus is more than just a site of ribosome assembly and that it shows functional overlap with Cajal bodies as a more general hub for the processing of non-coding RNAs. As such, the nucleolus contributes to the biosynthesis of transfer RNA (tRNA) and the assembly of various ribonucleoprotein complexes, among which small nuclear and small nucleolar ribonucleoproteins (snRNPs and snoRNPs, respectively), and the signal recognition particle (SRP) [6]. Furthermore, it contributes to DNA damage repair (to the surveillance of ribosomal DNA, rDNA), integrates signals related to cell cycle control, apoptosis, and stress [7, 8], and has been proposed to serve as a buffering matrix for unfolded nuclear proteins [9].

Structurally, the nucleolus forms around tandem repeats of ribosomal DNA that cluster in nucleolar organizer regions (NORs) on acrocentric chromosomes and is organized into three strata: the fibrillar center (FC), dense fibrillar component (DFC), and granular component (GC). The transcription of rRNA occurs at the FC–DFC interface, while processing begins in the DFC and is completed in the GC, where ribosome assembly commences [10]. However, the nucleolus is not delineated against the nucleoplasm by a boundary membrane and, therefore, not considered as an organelle in the classical sense.

Molecularly, the nucleolus has been intensely investigated too: First insight into nucleolar core constituents came from biochemical fractionation analyses [11]. Later studies used quantitative proteomics and investigated how the nucleolar proteome redistributes in response to transcriptional inhibition and across the cell cycle [12]. Complementary imaging-based approaches, notably the Human Protein Atlas [13] and high-resolution nucleolar mapping [14], have localized nucleolar proteins to sub-compartments and linked them to protein disorders. However, due to its function-driven nature, there is no universal nucleolar composition and, to date, no targeted enrichment method (in particular, no subcellular FACS) has been used to characterize the nucleolus in mammals.

In the model plant organism *Arabidopsis thaliana*, by contrast, fluorescently labeled fibrillarin 2 was used to sort nucleoli from formaldehyde-fixed tissue [15]. This technique, known as FANoS (fluorescence-activated nucleolar sorting), has been successfully applied to investigate the methylation status of rDNA genes [15] and to elucidate nucleolus-associated chromatin domains [16]. Proteomics of fibrillarin-sorted plant nucleoli further revealed that constituents of the 26S proteasome localize in the nucleolus and that proteasome activity and nucleolar organization appear to be linked in *Arabidopsis* [17]. Although the proteasome is usually excluded from the nucleolus in mammalian cells, these studies still demonstrate that subcellular FACS has the potential to enrich nucleolar constituents, even without a membrane envelope.

Based on the above pioneering work in *Arabidopsis thaliana* [15], we herein propose a FACS-based method for analyzing native mammalian nucleoli, mn-FANoS. Following GFP-tagged nucleophosmin 1 (NPM1) in BC-derived cells, mn-FANoS confirmed hundreds of established nucleolar markers and identified new factors not previously linked to the nucleolus.

## Results

MCF-7 cells were genetically modified to constitutively express GFP-tagged NPM1, an established marker of mammalian nucleoli [18]. In line with a preferential nucleolar localization, confocal microscopy confirmed a predominantly intranuclear, focal compaction of the fusion protein in the derived MCF-7 GFP-NPM1 cells (Figure 1A; left). Intriguingly, GFP-NPM1 positive particles were found to persist after cell lysis (Figure 1A; right) and still corresponded to the expected size of nucleoli (3 to 9 µm in actively proliferating cells, [19]) when worked up in RAPPL, a buffer recently developed for the isolation of ribonucleoprotein complexes [20]. This observation prompted us to analyze the composition of GFP-NPM1 positive nucleolar condensates in greater detail.

**Figure 1.**
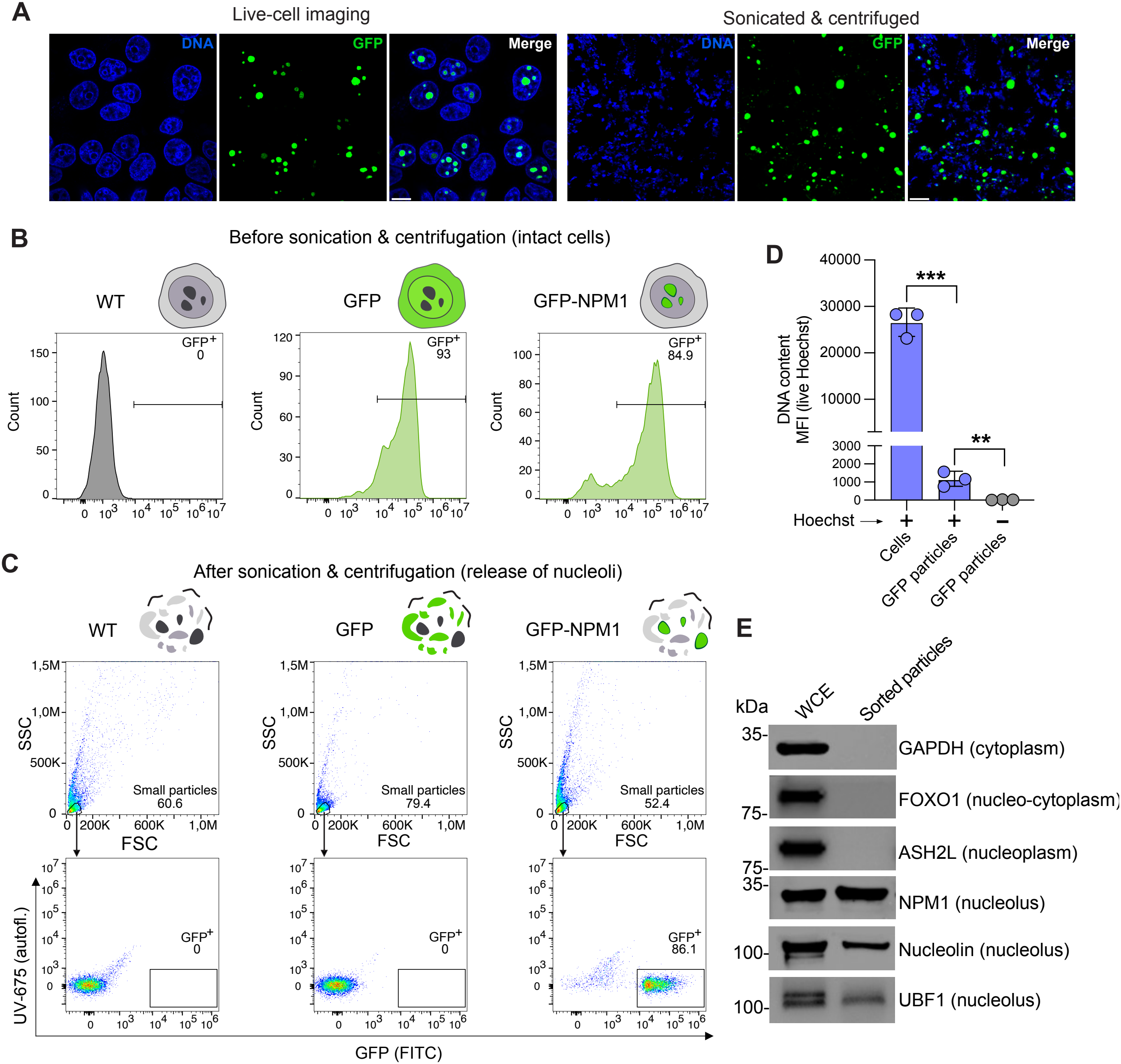
Implementation of mn-FANoS as a tool for nucleolar enrichment. **(A)** Single-plane live-cell confocal microscopy of MCF-7 cells expressing GFP-NPM1 (left); confocal Z-stack and 3D reconstruction after cell lysis (nucleolar release, right). DNA was stained with live Hoechst; scale bars represent 10 µm. **(B)** Representative histograms indicating the percentage of GFP-positive cells in each cell type analyzed. MCF-7 wild type (left), MCF-7 GFP (center), and MCF-7 GFP-NPM1 (right). **(C)** Flow cytometric analysis of samples after release of nucleoli, derived from the three indicated cell types. Numbers inside graphs indicate the percentage of events (cells or particles) per gate. **(D)** Quantification of Hoechst fluorescence intensity as a proxy of DNA-content in whole cells or GFP-positive particles. Data points represent biological replicates. Statistical analysis: unpaired Student’s t-test; **, p < 0.01; ***, p < 0.001. **(E)** Western blotting of whole-cell extracts (WCE) and TCA-precipitated proteins from sorted nucleolar particles. Membranes were incubated with the indicated antibodies.

First, we subjected MCF-7 wild type (WT, negative control), MCF-7 GFP (GFP, internal control), and MCF-7 GFP-NPM1 cells (GFP-NPM1, analyte) to fluorescence-activated cell sorting with or without cell lysis. Flow cytometric analysis of intact cells showed that 85 % of the analyte expressed the GFP marker (Figure 1B). When analyzing lysed samples and gating for small particles (to exclude persisting, unlysed cells), a population of GFP-positive events was noted that distinctively separated from non-fluorescent debris (Figure 1C; bottom right). This population was absent in samples derived from WT and GFP controls (Figure 1C; left and center), defining these events as NPM1-containing, supposed nucleoli.

To test this assumption, cells were treated with live-Hoechst stain and FACS-analyzed to probe for DNA content in NPM1-positive particles. Compared to unstained controls, GFP-NPM1 condensates were indeed positive for DNA (Figure 1D). However, they were approximately 30-fold less intensely stained than the parental MCF-7 GFP-NPM1 cells. This is consistent with a selective compaction of rDNA in nucleoli, which accounts for no more than 0.3 % of the human genome [21]. In any case, the presence of DNA in GFP-NPM1-sorted particles delineates these events against mere proteinaceous aggregates or exclusively RNA-based ribonucleoprotein condensates.

These results encouraged us to next analyze the composition of GFP-NPM1 particles by SDS-PAGE and Western blotting (Figure 1E). The sorted particles were positive for the nucleolar markers NPM1 (endogenous), UBF1, and nucleolin, but negative for markers of nucleoplasm (ASH2L), nucleo-cytoplasmic shuttling (FOXO1), and cytosol (GAPDH). Thus, direct protein testing by Western blotting confirmed the sorting of compositionally distinct particles from MCF-7 cells, with molecular markers pointing to a nucleolar origin. What is more, the UBF1 and nucleolin signals in sorted particles slightly deviated from the corresponding signatures in the whole-cell extract (small mass changes compatible with post-translational modification). This suggests spatio-functional specification in the context of NPM1-positive, supposed nucleoli (Figure 1E).

To substantialize these observations, we decided to conduct a proteomics investigation of GFP-NPM1-sorted particles, which identified approximately 2000 proteins compared to 7000 in corresponding controls (Figure S1A and Table S1). The comparability of biological replicates (n=3) was excellent with Spearman correlations of ρ > 0.9 for nucleolar replicates, and ρ > 0.98 for whole-cell controls (Figure S1B and S1C, respectively). Proteins detected in ≥ 2 nucleolar preparations were further considered (2345 in total), and their intensity compared with that observed in the whole-cell lysate. This led us to the following result (Figure 2A and Table S2): 1709 hits showed significance in our enrichment analysis (cut-off: log_2_ ± 1). 1402 factors were depleted, 307 enriched by mn-FANoS, among which established markers of the nucleolus such as nucleolin (NCL), nucleophosmin (NPM1), and fibrillarin (FBL). We consider the 307 enriched hits as core constituents of GFP-NPM1 particles.

**Figure 2.**
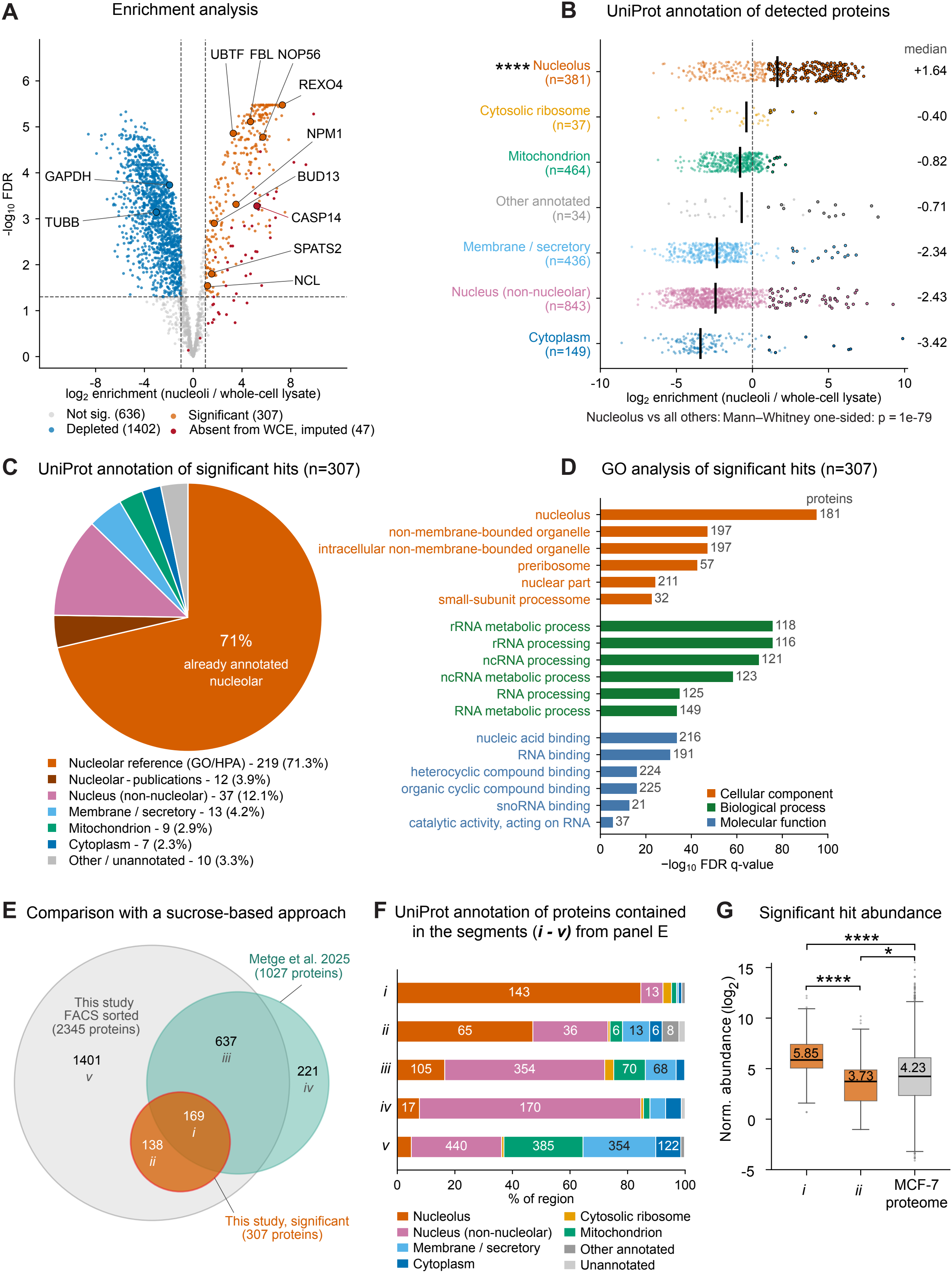
Proteomic analysis of nucleolar particles enriched by mn-FANoS. **(A)** Volcano plot indicating the enrichment score and false discovery rate (FDR) of 2345 hits detected in NPM1-sorted samples. **(B)** Hit assignment to subcellular compartments based on UniProt annotations (significantly enriched hits encircled). **(C)** Pie chart analysis illustrating the subcellular distribution of significantly enriched hits. **(D)** GO analysis of significantly enriched hits. Bars indicate the FDR for the top 6 GO term assignments in the categories Cellular Component, Biological Process and Molecular Function. **(E)** Euler diagram comparing 2345 proteins detected in NPM1-sorted particles (this study), with 1027 proteins detected in MCF-7 derived nucleolar preps (sucrose-cushion based fractionation; Metge et al., reference 23). **(F)** Protein composition per Euler segment (panel E). **(G)** Comparison of abundance (log_2_ ppm, proteins in segments *i* vs *ii* vs the MCF-7 proteome (n = 7,021)). Numbers in boxes represent the median; proteins non-detected in the WCE (n = 47) were excluded; two-sided Mann–Whitney U test; *, p < 0.05; ****, p < 0.0001.

When stratifying the data by subcellular distribution (all 2345 MS hits, localization according to UniProt), the nucleolar compartment alone showed a positive enrichment (median log₂ = +1.64), while constituents of other compartments were consistently underrepresented in NPM1 particles, both individually (Figure 2B) and in a pooled analysis (nucleolar compartment vs all other compartments, Mann–Whitney one-sided p = 1 x 10⁻⁷⁹).

We then focused our attention on the 307 significantly enriched hits: 219 (71.3 %) of which already had a nucleolar annotation, either in the Human Protein Atlas (HPA) or according to Gene Ontology 0005730, nucleolus cellular component [22]. Twelve more (3.9 %) were not reported as nucleolar in these sources but had been described as nucleolar in at least one independent publication (DOIs provided in Table S2). Thus, 75.2 % of proteins significantly enriched from MCF-7 cells by mn-FANoS had previously been described as nucleolar (Figure 2C).

An extended classification by Gene Ontology (Figure 2D) revealed that the 307 significantly enriched hits showed the greatest overlap with the following GO categories: “Nucleolus” for Cellular Component (CC), “rRNA metabolic process” for Biological Process (BP), and “Nucleic acid binding” for Molecular Function (MF). Thus, several independent analyses indicate that mn-FANoS can be applied to enrich the nucleolar compartment.

Next, to compare mn-FANoS with the current standard technology in the field (i.e., cell fractionation from sucrose cushions), we matched our results with a recently published nucleolar proteomics report involving, among other cell lines, MCF-7 (Metge et al., [23]). This comparison revealed that 806 hits detected by cell fractionation (out of 1027 in ref. 23) fall within our dataset, and that 169 of our significantly enriched hits (307, log_2_ > 1) still overlap with the reference prediction (Figure 2E). 84.6 % of these shared hits are annotated as nucleolar proteins by UniProt, thus validating both approaches, cell fractionation and mn-FANoS, as complementary tools for nucleolar investigation (Figure 2E; segment *i*).

However, different from the reference works, we here use statistical power (n=3) and a stringent enrichment cut-off (log₂ > 1) to eliminate false positives from our datasets. Consequently, factors uniquely enriched by mn-FANoS (segment *ii* in Figure 2E and 2F) are rich in nucleolar entries (65 of 138 = 47 % according to UniProt), whereas factors uniquely reported in the reference (segment *iv* in Figure 2E and 2F) are near universally non-nucleolar according to UniProt (204 of 221 = 92.5 %).

To explain this difference and compare both approaches regarding sensitivity, we next asked whether the nucleolus-enriched proteins reported in both studies (here and in ref. 23) differ in abundance from those selectively recovered by mn-FANoS (this study alone). Indeed, proteins consistently detected by mn-FANoS and cell fractionation (Figure 2G; segment *i*) are substantially more abundant in the MCF-7 proteome than those uniquely reported here (Figure 2G; segment *ii*). This suggests that compared with classical cell fractionation approaches (specifically, ref. 23), mn-FANoS is more sensitive (recovers more, specifically, also low-abundance proteins) and, consequently, provides for a deeper insight into the nucleolar proteome (Figure 2G).

To underscore this claim and validate the predictive significance of mn-FANoS, we decided to concentrate our further attention on factors from segment *ii* that, although passing the same selection criteria as established nucleolar constituents, had not been annotated as nucleolar in public databases before. Guided also by the availability of respective detection reagents, we decided to center our validation experiments on SPATS2, BUD13, and Caspase 14, which had been enriched with log_2_ scores of 1.51, 1.73, and 5.22, respectively. Functionally, SPATS2 and BUD13 are RNA-binding proteins, while CASP14 encodes a non-apoptotic caspase involved in epithelial differentiation [24–26].

In a first attempt, we referred to a bioinformatics prediction tool for nucleolar localization signals (NoLS) [27]. Of the three factors investigated, only SPATS2 and BUD13 were predicted to contain sequence motifs that may qualify as NoLS (Figure S2A and S2B). No such element was predicted for Caspase 14 (Figure S2C), but a NoLS is not prerequisite for nucleolar localization. Rather, while SPATS2 and BUD13 are predicted to have autonomous targeting potential, Caspase 14 may be indirectly targeted to the nucleolus, for example, by “piggyback” transport.

Indeed, subsequent confocal microscopy confirmed that all three candidates (SPATS2, BUD13 and Caspase 14) localize to the nucleolus in MCF-7 cells, just as predicted by mn-FANoS (Figure 3A-C). In detail, although mostly cytoplasmic, SPATS2 showed a further, selective nucleolar localization with nucleoplasmic exclusion (Figure 3A). BUD13 stained the entire nucleus (i.e., the nucleolus and the nucleoplasm) in all cells examined and accumulated in the nucleoli of some (Figure 3B). Caspase 14, finally, stained nuclear foci (supposed nuclear speckles), but also located inside the nucleolus (Figure 3C). Thus, although none of the candidates located exclusively to the nucleolus, all of them stained the compartment distinctly.

**Figure 3.**
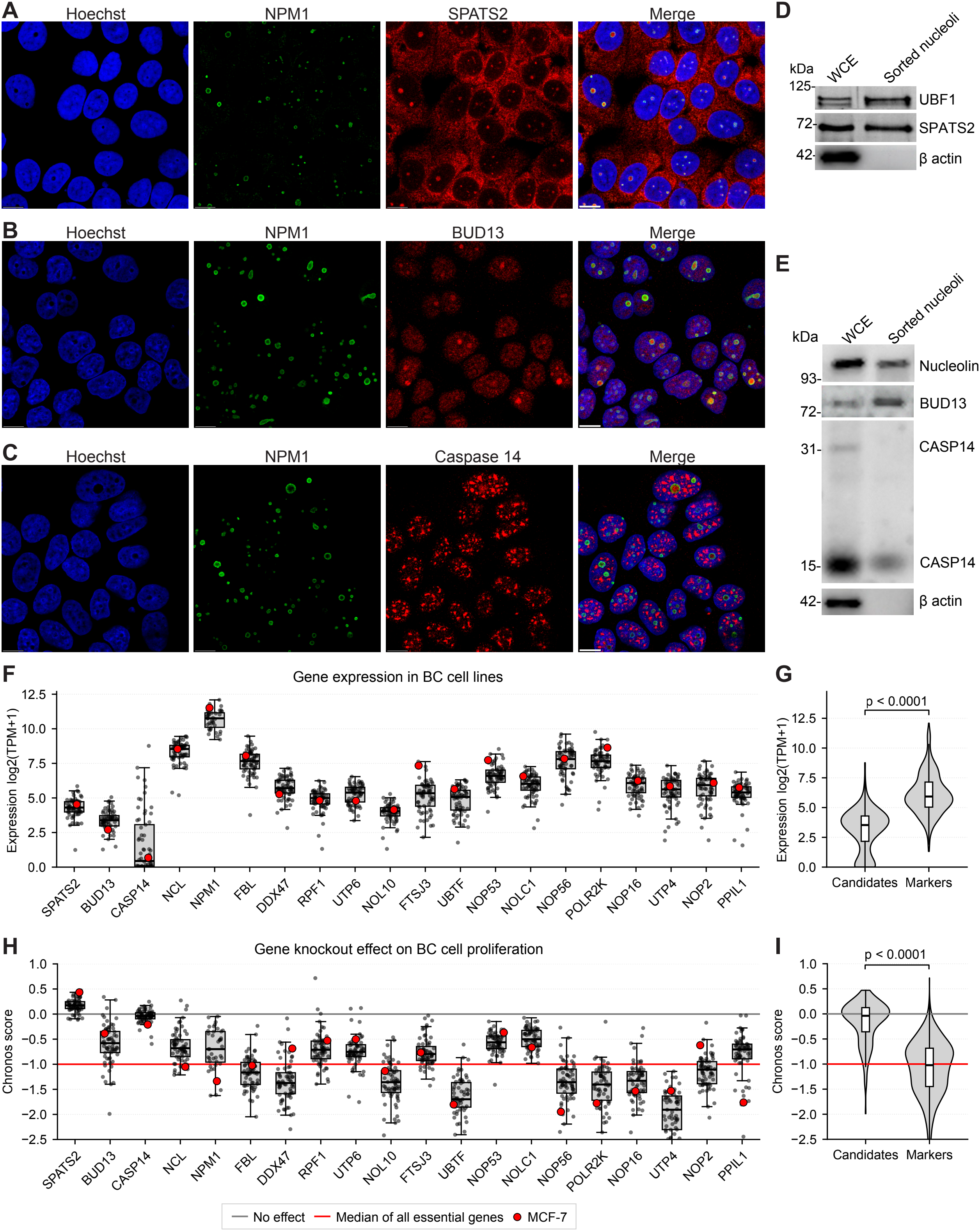
Validation of nucleolar candidates identified by mn-FANoS. **(A-C)** Single-plane confocal micrographs of wild type MCF-7 cells, fixed and co-stained with anti-NPM1 and either anti-SPATS2 (panel A), anti-BUD13 (panel B), or anti-Caspase 14 (panel C). DNA was stained with Hoechst; scale bars represent 10 µm. **(D and E)** Western analyses of whole-cell extracts (WCE) and TCA-precipitated proteins from sorted nucleolar particles. Membranes were probed with the indicated antibodies. **(F)** mRNA expression of candidates and marker genes (names indicated). Log_2_ (TPM + 1) as given by DepMap. Each dot indicates one BC cell line (n = 67, exceptions: NPM1 (n = 38), POLR2K (n = 62); MCF7 in red). **(G)** Violin plots indicating pooled expression levels of candidates vs marker genes. Groups were compared with a two-sided Wilcoxon signed-rank test. Lines indicate medians. **(H)** CRISPR knockout effect (Chronos score) for candidate and marker gene as given by DepMap. **(I)** Violin plots indicate pooled Chronos scores of candidates vs marker genes. Groups were compared with a two-sided Wilcoxon signed-rank test. Lines indicate medians.

To gain further confidence in the nucleolar localization of SPATS2, BUD13, and Caspase 14, we subjected mn-FANoS-sorted particles to Western blotting and probed for our candidate proteins. SPATS2 and BUD13 were detected at their expected molecular weight in both whole-cell lysate and nucleolar particles, where they co-enriched with the nucleolar marker proteins UBF1 and nucleolin (Figure 3D and 3E, respectively). Caspase 14, by contrast, was detected as two bands (of 15 and 30 kDa), of which only the smaller co-enriched with nucleoli (Figure 3E). Consequently, while molecular dualism has been reported for Caspase 14 on several occasions before (the antibody supplier’s website also lists two variants), mn-FANoS points to a selective role of the smaller form in the nucleolus. Overall, Western blotting and microscopic inspections consistently validate a nucleolar localization of SPATS2, BUD13, and Caspase 14, although their localization is indeed not restricted to the nucleolus.

The expression levels and growth phenotypes of most human proteins are nowadays available from databases. Of these, DepMap [28] contains information on 67 BC-derived cell lines, including MCF-7. Taking this data for reference, the mRNA levels of SPATS2, BUD13, and CASP14 are much lower in BC-cells than those of classical markers of the nucleolus (NCL, NPM1, and FBL), and still lower when compared with 14 markers listed as nucleolar references by the human protein atlas (HPA, https://www.proteinatlas.org/humanproteome/subcellular/nucleoli; Figure 3F and 3G). Thus, transcriptomics investigations across 67 BC-cell lines confirm that factors newly identified by mn-FANoS have a lower expression level than established hallmarks of the nucleolus (as indicated in Figure 2G, where we refer to normalized protein abundance in our MCF-7 proteome). As ribosome biogenesis is linked to cell cycle progression and many nucleolar factors are essential in their own right, we also wanted to check the growth phenotypes of our candidates. The DepMap data inform that, with the exception of BUD13 in individual cell lines, a knock-out of SPATS2, BUD13 or Caspase 14, is overall permissive under standard cell-culture conditions (Figure 3H). Also in a pooled analysis, the candidates’ median was assigned a Chronos score of 0.0 by DepMap (no growth effect), whereas the median of nucleolar references overlapped with that of essential genes (Figure 3I). This is all the more interesting, because in The Cancer Genome Atlas (TCGA), SPATS2, BUD13, and Caspase 14 show significant expression-fold changes in BC patients vs healthy controls (Figure S3A), and correlate with unfavorable prognosis in subtypes of breast cancer (Figure S3B). Thus, mn-FANoS has predictive significance for nucleolar constituents of low abundance, which appear phenotypically insignificant under enriched 2D-culture conditions *in vitro*, but correlate with pathological manifestations in disease settings *in vivo*.

Finally, since the nucleolus is a highly dynamic organelle, we wondered if mn-FANoS has a technological applicability beyond the mapping of nucleolar content, specifically, in the investigation of nucleolar dynamics. Various stimuli are known to affect nucleolar composition and spatio-temporal organization [29], and the anticancer agent actinomycin D (ActD), in particular, is well established to induce the translocation of NPM1 from the nucleolus to the nucleoplasm [8, 30, 31]. As a proof of principle, we therefore examined if ActD would affect signal intensity and prevalence of GFP-NPM1 particles. Indeed, in the MCF-7 GFP-NPM1 reporter line, the fluorescent signal changed from nucleolar in the control to nucleolar and nucleoplasmic upon treatment with ActD (Figure S4A). These findings were confirmed by flow cytometric analysis, which revealed that neither the number of GFP-positive cells nor their median fluorescence intensity (MFI) was changed by ActD (Figure S4B-D). The fluorescent intensity of GFP-NPM1 particles, by contrast, was generally reduced and the signal even excluded from some (Figure S4E-G). Consistent with the recovery of nucleolar markers in GFP-NPM1 particles, this sensitivity towards ActD further validates our FACS-analyzed particles as nucleoli. What is more, the actinomycin assays inform that mn-FANoS can be adapted to functional investigations, including drug testing.

Overall, our results demonstrate that mn-FANoS is sensitive enough to identify novel proteins of hitherto unrecognized nucleolar localization, which may have been missed in the past due to low expression and/or competing interactions in other compartments. Complemented by microscopy, mn-FANoS can also be used to map adaptive changes in nucleolar composition and treatment-imposed nucleolar dynamics. This makes mn-FANoS a versatile tool for future research on the nucleolus.

## Discussion

We herein describe a method for the isolation and molecular-functional characterization of the mammalian nucleolus. This FACS-based approach, which we refer to as “mn-FANoS” (mammalian native Fluorescence-Activated Nucleolar Sorting), represents a methodological advancement over existing techniques, where nucleoli are traditionally enriched by cell fractionation, specifically by centrifugation through sucrose cushions [11, 12, 23]. To the best of our knowledge, subcellular FACS has not been previously applied to the investigation of mammalian nucleoli, and it seems in hindsight, the nucleolus may have evaded this technology mainly for three reasons: (i) If not labeled with a decisive marker (such as GFP-NPM1 in mn-FANoS) the nucleolus falls into parts of a FACS plot that most researchers refer to as “debris” and tend to ignore when establishing a gating strategy, (ii) the nucleolus is not delineated by a membrane boundary, so - given the system’s inherent shear forces and dilution in sheath fluid – an enrichment by FACS may have been considered unfeasible in the past (at least without prior fixation), and (iii) recent advancements in the isolation of ribosomal particles – faster and less disruptive than ever before [20] – open up a new path to the investigation of ribonucleoprotein assemblies in general.

Although a similar approach has been developed for plant cells, which was successfully used for investigating the methylation status of rDNA genes [15], and the epigenetic status of nucleolus organizer regions [32], our study applies subcellular FACS to the analysis of mammalian cells. Moreover, unlike the method used in plant cells, our approach does not rely on formaldehyde fixation, which can alter subcellular protein localization [33], including nucleolar proteins [34]. mn-FANoS, by contrast, allows for the isolation of nucleolar condensates under native conditions and generates data with considerable overlap to existing mammalian nucleolar profiles (e.g., reference [23]). This clearly validates both the methodological approach and the analysis tools we developed to assess them. Hence, mn-FANoS is an attractive tool to study the composition of mammalian nucleoli, which can be used to complement, extend, or revise data obtained through cell fractionation.

To underscore the predictive significance of mn-FANoS, we chose three candidate proteins not described as nucleolar in any database or proteomic study before [12, 23, 35]. These candidates (SPATS2, BUD13, and Caspase 14) are discussed individually below.

SPATS2 has neither been annotated as nucleolar, nor studied in the specific context of breast cancer before. Rather, SPATS2 has been demonstrated as a driver of hepatocellular carcinoma cell proliferation through epigenetic signaling [36] and the TRIM44-STAT3 pathway [26]. Nonetheless, the TCGA database indicates a significant mRNA overexpression of SPATS2 in all subtypes of breast cancer, and a correlation of elevated SPATS2 expression with poor patient outcome in BC subtypes (Figure S3A and S3B). These observations highlight SPATS2 as an understudied factor in human breast cancer, and future studies are needed to better define the nucleolar significance in this context.

BUD13 is a component of the spliceosomal retention and splicing (RES) complex. It acts as an RNA-binding protein that promotes efficient splicing of weak, GC-rich introns and so limits intron retention [25]. Similarly to SPATS2, to our knowledge, no study has yet directly examined BUD13 expression or function in breast cancer. However, several studies have linked BUD13 to other cancers. In glioblastoma, BUD13 was shown to stabilize CDK12 mRNA, and knockdown of BUD13 led to decreased growth of U251 and U373 xenografts in nude mice [37]. In colon cancer, somatic BUD13 mutations (R156C and R230Q) evade inhibitory phosphorylation by RSK3. The mutant protein blocks assembly of the Fbw7–Cul1 complex, thereby stabilizing oncogenic Fbw7 substrates and promoting tumor growth [38]. In prostate cancer, circSERPINA3 recruits BUD13 to stabilize SERPINA3 mRNA [39]. Finally, a pan-cancer bioinformatic analysis linked high BUD13 expression to poor survival in several tumor types, most notably hepatocellular carcinoma [40]. However, a further significance for breast cancer, and a specific involvement of the nucleolus in this context, remain to be further investigated.

Caspase 14, finally, is mostly expressed in suprabasal layers of epidermis and hair follicles, where its proteolytic activity is linked with keratinocyte differentiation and stratum corneum formation [24]. It protects against epidermal UV-damage and water loss [41]. Moreover, Caspase 14 is over-expressed in breast ductal carcinoma [42], and while its functional significance in this context is still under investigation, nuclear (yet no selective nucleolar) localization of Caspase 14 has been reported in MCF-7 cells, too [43]. Further complexity comes from biochemical investigations, which indicate multiple protein isoforms and/or processing intermediates of Caspase 14 [44]. Also in our hands, the protein showed two variants in the whole cell lysate, of which only the smaller enriched with NPM1 (Figure 3E). Although no NoLS was predicted for Caspase 14 (Figure S2C), immunoblotting and microscopy jointly validated its nucleolar localization. Overall, the data suggest that Caspase 14 may be indirectly targeted to the nucleolus (e.g., by piggyback transport) and that only a specialized form of the protein (an approximately 15 kDa variant) attains local significance there. An intriguing hypothesis which, however, requires further investigation.

Multiple reasons may help explain why these constituents have not been annotated as nucleolar in the past: First, none of the candidates (neither SPATS2, BUD13, nor Caspase 14) showed an exclusive nucleolar localization in our hands (Figure 3 A-C), and far too often is a “nucleolar-nucleoplasmic” localization indiscriminately referred to as “nuclear” in the literature. Hence, a lack of descriptive precision is one factor to be considered. Second, SPATS2, BUD13, and Caspase 14 appear to be expressed at a low level in BC-cells (Figure 3F and 3G), and a weak and moreover dispersed signal is technically difficult to track. Third, the significance of SPATS2, BUD13, and Caspase 14 may be conditional and not immediately evident from cell line experiments. Indeed, although neither candidate is essential for cell growth under enriched cultivation conditions *in vitro* (Figure 3H and 3I), all three show differential expression and correlate with patient outcome in subsets of breast cancer (Figure S3). Thus, multiple reasons may help explain why SPATS2, BUD13, and Caspase 14 have not been reported as nucleolar before.

Noteworthy, although we developed mn-FANoS to investigate the nucleolar composition in a sample of interest, we find evidence that the technology can also be used to record nucleolar dynamics (specifically, in cells stressed with actinomycin D, Figure S4). This proof-of-concept experiment provides a framework for studying nucleolar adaptations in response to various stimulants and perturbations. Indeed, the nucleolus is well known to undergo substantial remodeling in response to stress, including DNA damage, inhibition of RNA polymerase I transcription, cell-cycle arrest, metabolic perturbation, and other conditions that affect cellular homeostasis [12, 29]. Such condition-specific changes can now be followed by mn-FANoS and the technology implemented, for example, in drug testing.

Taken together, we herein propose mn-FANoS as a reproducible, user-friendly, and cost-effective method to examine the mammalian nucleolus under native (i.e., non-fixed, non-crosslinked, non-embedded) conditions. This is expected to spark interest in areas of research where a complementary tool for nucleolar investigation will be foreseeably welcomed, such as ribosome biogenesis and stress signaling. Moreover, from an applied perspective, we provide proof of concept that mn-FANoS can be adapted to the investigation of nucleolar proteome dynamics, specifically, drug responses in the nucleoli of cancer cells. We thus foresee a broad technological applicability for mn-FANoS.

### Study Limitations

mn-FANoS relies on the generation of reporter cell lines that express a nucleolar marker to track (such as, e.g., GFP-NPM1). This necessitates cell sorting (to ensure sufficiently pure and homogeneous analytes), which may not be equally suitable for all cell types and difficult when working with samples of low proliferative capacity (e.g., primary cells). Also, because ectopic expression may affect subcellular localization [34, 45, 46], we recommend that any proteomic results obtained with mn-FANoS be cross-validated by independent technology (e.g., confocal microscopy and Western blotting, as done in this study). Still, the key advancement of mn-FANoS over existing technology (subcellular FACS of fixed nucleoli, [15]) is the avoidance of chemical modifiers (no crosslinking, fixation, or embedding reagents) which are prone to cause artifacts. As a potential consequence, however, we noted that parts of our preparations were lost in the sorting process (likely due to interactions with FACS-tubing, which is not generally surface-coated to prevent adhesion). Hence, the cell number can be rate-limiting, and although losses may be met with upscaling, the sorting time imposes a technical limitation and hazard for disintegration too. Despite these existing limitations, we advocate mn-FANoS as an essentially native method of nucleolar investigation. Finally, we acknowledge that any cross-study comparison, such as with reference 23, is limited by instrumentation, acquisition mode, and sample input.

## Material and Methods

### Cell Culture and Generation of Cell Lines

MCF-7 cells were purchased from DSMZ, Braunschweig, Germany (ACC-115) and, for standard culture, grown in RPMI (Cat. No. R0883) supplemented with 10 % fetal calf serum, 2 mM L-glutamine (Bioconcept, #5-10K00-H), and antibiotics (Pen/Strep; GIBCO, #15140). Cells were seeded in 6-well plates (5 x 10^5^ cells per well) and transfected with 1 µg of GFP-NPM1 plasmid (Addgene, #17578), using Lipofectamine 2000 (Thermo Fisher, #11668019) according to the manufacturer’s instructions. The next day, the medium was changed. After an additional 24 h of incubation, geneticin (Thermo Fisher, # 10131035) selection was performed for 7 days at a concentration of 500 µg/mL. The cells were allowed to grow without selection for another week, and eventually sorted for GFP-expression using a FACS Aria cell sorter (Becton Dickinson).

### Nucleolar Particle Isolation and Flow Cytometry

One T175 flask of cells containing approximately 2 x 10^7^ MCF-7 cells expressing GFP-NPM1 was harvested by trypsinization, the suspension transferred to a 15 mL tube and topped with 15 mL of ice-cold PBS to quench the reaction. The cells were pelleted at 200 x g for 5 min. The supernatant was aspirated and the pellet resuspended in 2.5 mL of ice-cold RAPPL buffer (100 mM HEPES·KOH, pH 7.5, 50 mM KCl, 10 mM Mg(OAc)_2_, 1 mM DTT) supplemented with protease inhibitors (Complete®, Merck # 4693132001, 1 pill/10 mL) and Ribonuclease Inhibitor (RNasin, Promega # N2111, 1:1000). The cell suspension was sonicated using a Bandelin Sonoplus HD 3200 probe sonicator. Three pulses of 10 s each (amplitude set to 25 %, intervals of 30 s on ice in between) disrupted > 99% of cells and induced the release of nucleoli (light microscopic inspection). Of note, to induce optimal cell lysis, it is imperative that the sonicator probe is submerged and does not contact the tube wall. Lysates were split in half, distributed to two Eppendorf tubes, and centrifuged using a swing-out rotor at 600 x g, for 5 min at 4 °C. Supernatants were discarded, 250 µL of ice-cold RAPPL buffer added, and pellets homogenized with a P1000 pipette. The tube contents were again pooled (500 µL final volume) and analyzed on either a Cytoflex LX (Beckman Coulter) or FACS Aria sorter (Becton Dickinson), depending on application. Each sorted sample came from a single T175 flask.

### Antibodies

Anti-ASH2L (#5019), UBF1 (#35663), Beta actin (#3700), GAPDH (#5174), Nucleolin (#14574S), FOXO1 (#2880), anti-mouse HRP (#7076) were purchased from Cell Signaling Technology. Anti-rabbit HRP was purchased from GenScript (# A01827), anti-NPM1(#60096-1-Ig), anti-SPATS2 (#32517), and anti-BUD13 (#20163-1-AP) from Proteintech, anti-Caspase 14 (#ab174847) from Abcam, and anti-rabbit 800CW (#926-32211) and anti-mouse 680RD (#926-68070) from LICORbio. For microscopy, anti-mouse Alexa 488 (#A-11029) and anti-rabbit Alexa 647 (#A-21245) were purchased from Life Sciences.

### TCA Precipitation

Trichloroacetic acid (Merck, #T0699) was added to FACS-sorted samples to a final concentration of 0.15 g/mL. Samples were vortexed and then incubated on ice for 1 hour. Tubes were centrifuged at 14000 RPM in a table-top microcentrifuge for 10 minutes at 4 °C. The supernatant was discarded and the faint pellet washed with 250 µL of ice-cold acetone (same centrifugation parameters as before). The supernatant was again discarded, and the pellet air-dried for 15-20 seconds. For Western analyses, samples were supplemented with 50 µL of 1x sample buffer (Genscript, #MB01015), and neutralized with 0.25 µL of ammonia. For proteomics, pellets were resuspended in 50 µL of 100 mM Tris-HCl pH 7.5, supplemented with 5% SDS, and 10 mM TCEP. Sample were denatured at 95 °C for 5 min.

### Western Blotting

For whole-cell extracts, cell pellets from one million cells were frozen for a minimum of 15 min at -80 °C, then thawed and resuspended in 150 µL of 1x lysis buffer (Cell Signaling, #9803). Samples were worked up on ice, vortexed for 30 seconds in intervals of 10 minutes (3x), and cleared by centrifugation at 14 000 RPM, for 5 minutes at 4 °C. The supernatant was transferred to a new tube and protein quantification performed using Protein Assay Dye Reagent (Bio-Rad, #5000006). The lysate was mixed with an appropriate volume of 5x sample buffer, and proteins denatured at 95 °C for 5 min. For SDS-PAGE, 1-2 µg of protein were loaded next to 15 µL of TCA-precipitated material, and analyzed on a SurePAGE 4-20% gel (Genscript, M00657). Transfer was done using the Trans-Blot Turbo Mini (BioRad), onto 0.2 µm Nitrocellulose membrane (BioRad, #1704158). Membranes were blocked with 5 % non-fat milk dissolved in Tris-buffered Saline (TBS) containing 0.1 % Tween-20 (Merck, #P1379), and incubated with the indicated antibodies (1/1000, overnight at 4 °C, gentle agitation). Membranes were washed 3 x 20 min in TBST and incubated for 1h with secondary antibodies (1/3000) at room temperature. Depending on antibody, membranes were analyzed involving either chemiluminescent (Fusion FX, Vilber) or fluorescent (Odyssey M, LICORbio) detection.

### Confocal Microscopy

For live-cell imaging, GFP-NPM1 expressing MCF-7 cells were seeded to 8 well slides (Ibidi, #80826, 3 x 10^3^ cells per well). The next day, they were treated with DMSO or 12 nM of actinomycin D, and the incubation continued for 16 h. Right before the analysis, Hoechst 33342 (Thermo Fisher, # 62249) was added to the medium, at a concentration of 0.5 µg/mL. Slides were analyzed on a Leica Stellaris 8 Falcon confocal microscope, equipped with an incubation chamber providing for 37 °C at 5 % CO2 and humid atmosphere. The 3D reconstruction was done on acquired Z-stacks, using the LAS X 3D software module. For fixed samples, 2 x 10^5^ MCF-7 wild type cells were seeded onto glass coverslips, placed in 6-well cell culture plates, and left to adhere and propagate for 48 hours. Afterwards, the coverslips were fixed with 2 % PFA/PBS for 15 minutes, or ice-cold methanol for 5 minutes. Note that the anti-SPATS2 antibody performed best for methanol fixed samples, while anti-BUD13 and Caspase 14 were used with PFA-fixed cells. The coverslips were washed 3 times with PBS, incubated in 0.1 % Triton X-100/PBS for 10 minutes for cell permeabilization, blocked with RPMI (10 % FCS) for 30 min, washed again twice with PBS, and incubated for 2 h at room temperature with primary antibodies at the concentration indicated by the manufacturer (typically 1:100). Afterwards, the coverslips were rinsed 3 x 5 min with PBS, and then incubated for 1h at room temperature with the following secondary antibodies, either anti mouse Alexa 488 (Life Sciences, #A-11029) or goat anti rabbit Alexa 647 (Life Sciences, #A-21245), at a final concentration of 2 µg/mL. From this point onward, coverslips were kept in the dark, washed 3 x with PBS (supplemented with 0.5 µg/mL Hoechst in the first cycle), mounted on glass slides using Dako (#C0563) mounting media, and finally analyzed by confocal microscopy (equipment as detailed above).

### Mass Spectrometry and Proteomics Analyses

Proteins were alkylated in 20 mM iodoacetamide for 30 min at 25 °C and digested using S-Trap™ micro spin columns (Protifi) according to the manufacturer’s instructions. Shortly, 12 % phosphoric acid was added to each sample (final concentration of phosphoric acid 1.2 %) followed by the addition of S-trap buffer (90 % methanol, 100 mM TEAB pH 7.1) at a ratio of 6:1. Samples were mixed by vortexing and loaded onto S-trap columns by centrifugation at 4000 g for 1 min followed by three washes with S-trap buffer. Digestion buffer (50 mM TEAB pH 8.0) containing sequencing-grade modified trypsin (1/25, w/w; Promega, Madison, Wisconsin) was added to the S-trap column and samples incubated for 1 h at 47 °C. Peptides were eluted by the consecutive addition and collection by centrifugation at 4000 g for 1 min of 40 μL digestion buffer, 40 μL of 0.2 % formic acid and finally 35 μL 50 % acetonitrile, 0.2 % formic acid. Samples were dried under vacuum and stored at -20 °C until further use.

Peptides were resuspended in 0.1 % aqueous formic acid and 0.2 μg of peptides subjected to LC–MS/MS analysis using an Orbitrap Exploris 480 Mass Spectrometer fitted with an Vanquish Neo (both Thermo Fisher Scientific) and a custom-made column heater set to 60 °C. Peptides were resolved using an RP-HPLC column (75 μm × 30 cm) packed in-house with C18 resin (ReproSil-Saphir C18–AQ, 1.5 μm resin; Dr. Maisch GmbH) at a flow rate of 0.2 μL/min. Separation of peptides was achieved using the following gradient: 2 % Buffer B to 8 % Buffer B in 5 min, 8 % Buffer B to 25 % Buffer B in 45 min, 25 % Buffer B to 35 % Buffer in 10 min. Buffer A was 0.1 % formic acid in water and buffer B was 80 % acetonitrile, 0.1 % formic acid in water. The mass spectrometer was operated in DIA acquisition mode with a total cycle time not exceeding approximately 3 s. For MS1, the following parameters were set: Resolution: 120,000 FWHM (at 200 m/z), Scan Range: 390-910 m/z, Injection time: auto, Normalized AGC Target: 300 %. MS2 (SWATH) scans were acquired using the following parameters: Isolation Window: 10 m/z, HCD Collision Energy (normalized): 28 %, Normalized AGC target: 3000 %, Resolution: 15,000 FWHM (at 200 m/z), Precursor Mass Range: 400 – 900 m/z, Max. Fill Time: 22 ms, DataType: Centroid.

The acquired raw files were searched using SpectroNaut (v20.3, directDIA workflow, default settings) against a human database (downloaded from Uniprot on 20220222) using the following search criteria: full tryptic specificity was required (cleavage after lysine or arginine residues, unless followed by proline); 3 missed cleavages were allowed; carbamidomethylation (C) was set as fixed modification; oxidation (M), N-acetylation (N-term) were applied as variable modifications. Calculated protein intensities were exported and further processed.

### Enrichment Analysis

Peptides matching more than one gene identifier were removed from the dataset. Protein abundance was normalized based on intensities according to PaxDb [47, 48]. For proteins detected exclusively in NPM1-sorted samples (n = 47), whole-cell extract abundancies were imputed as recommended by the Perseus platform [49]. Differential enrichment between the nucleolar sorts and the WCE was tested with a moderated t-test in limma, version 3.68.5 [50], which was previously shown to be superior to standard t testing in detecting significant changes in protein abundance [51]. p values were corrected by the Benjamini–Hochberg procedure [52], and entries with an FDR < 0.05 and a log₂ enrichment > 1 considered significant (307 of 2345). UniProt (release 2026_04) served as a reference for protein categorization by subcellular localization.

### Gene Ontology (GO) Analysis

GO analyses were performed on the 307 significantly enriched hits in NPM1-sorted particles vs. all proteins detected in the control (whole-cell extract) using the GOrilla tool [53]. Results were exported, and the top 6 GO terms assigned to categories Cellular Component (CC), Biological Process (BP), and Molecular Function (MF) plotted in Figure 2D.

### DepMap and TCGA based Analysis

Gene dependency (CRISPR Chronos scores) and gene expression data for breast cancer cell lines were downloaded from the DepMap portal (DepMap Public 26Q3; https://depmap.org/portal/) and plotted in Python (v3.11.0) using Matplotlib software (v3.10.1). Patient sample expression data were derived from The Cancer Genome Atlas (TCGA) and analyzed using the GEPIA portal [54]. Specifically, for differential expression analysis, breast cancer samples were selected and categorized by subtype, using a log_2_ fold change of 0.2 and p-value of 0.01 for cut-off. Box plots were generated on a logarithmic scale. The GTEx dataset was selected as heathy tissue reference. For patient survival analysis, the quartile option was selected, and plots were generated for each gene and breast cancer subtype, individually.

## Acknowledgements

The research works presented were made possible through support from the Swiss National Science Foundation, specifically SNSF 10.004.128 granted to Thorsten Schaefer. Furthermore, we would like to thank Matthias P. Wymann for structural support and the provision of research space. Finally, we acknowledge technical support by the University of Basel core facilities, specifically, Gaël Auray from DBM Flow Cytometry, Pascal Lorentz from the Microscopy Core Facility, and Katarzyna Buczak from the University of Basel Proteomics Facility, whose advice and assistance were instrumental for the development of mn-FANoS.

## Data Availability

Mass spectrometry proteomics data associated with this manuscript have been deposited to the ProteomicsXchange consortium (PXD086696) and are accessible via MassIVE (MSV000103803). More data is available from the corresponding author upon reasonable request.

## Supplemental Figure Legends

**Figure S1.**
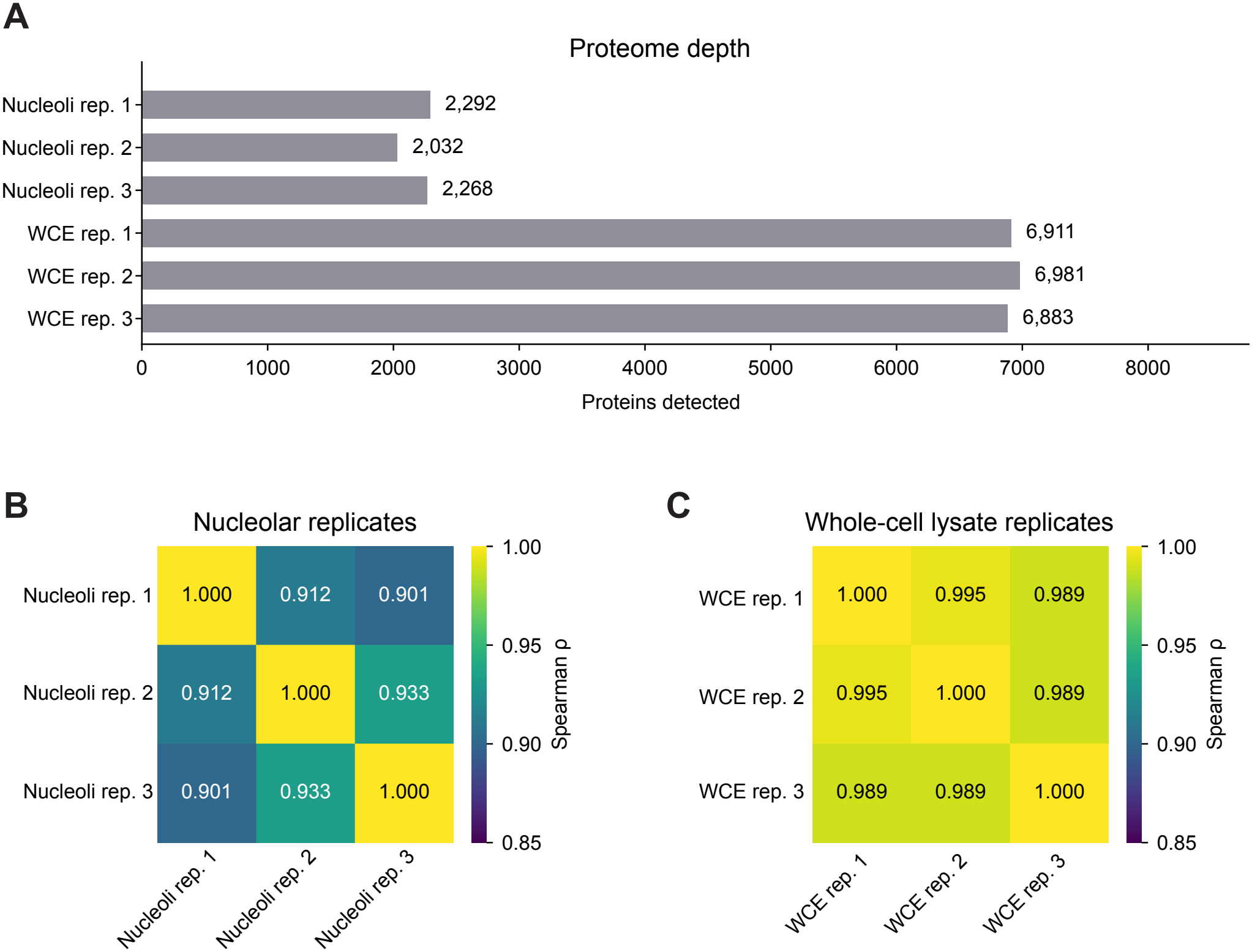
Reproducibility assessment of proteomic data generated in this study. **(A)** Bar plot indicating the total number of proteins detected in each biological replicate of sorted particles, and whole-cell extracts. **(B and C)** Spearman correlation analysis of nucleolar samples (panel B) and whole-cell extracts (panel C).

**Figure S2.**
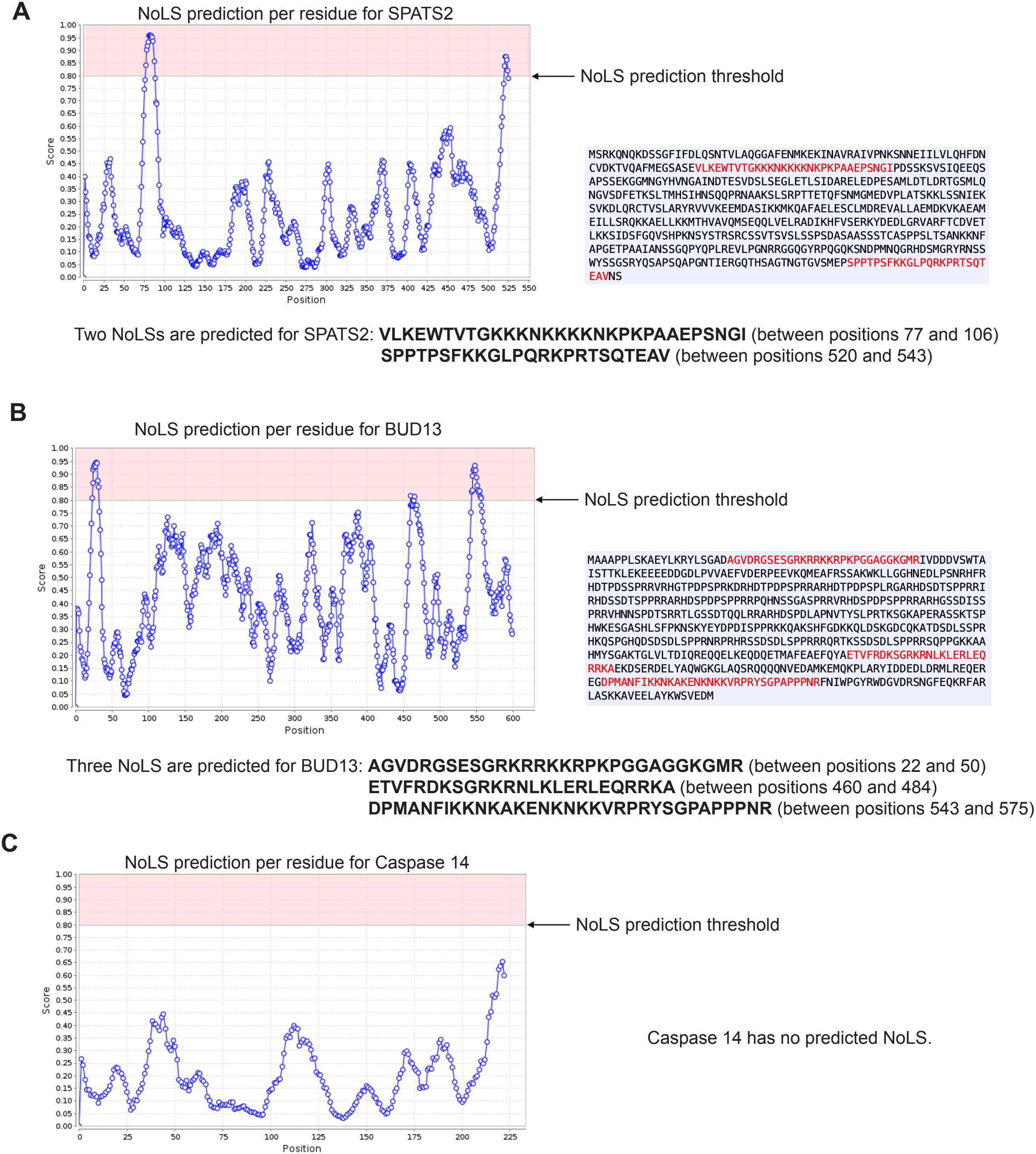
NoLS prediction of nucleolar candidates. **(A-C)** The amino acid sequences of human SPATS2 (panel A), BUD13 (panel B) and Caspase 14 (panel C), UniProt identifiers Q86XZ4, Q9BRD0, and P31944, respectively, were subjected to the nucleolar localization sequence detector, NoLS detector [27]. Sequence elements of SPATS2, BUD13, but not Caspase 14, fall within the red significance range.

**Figure S3.**
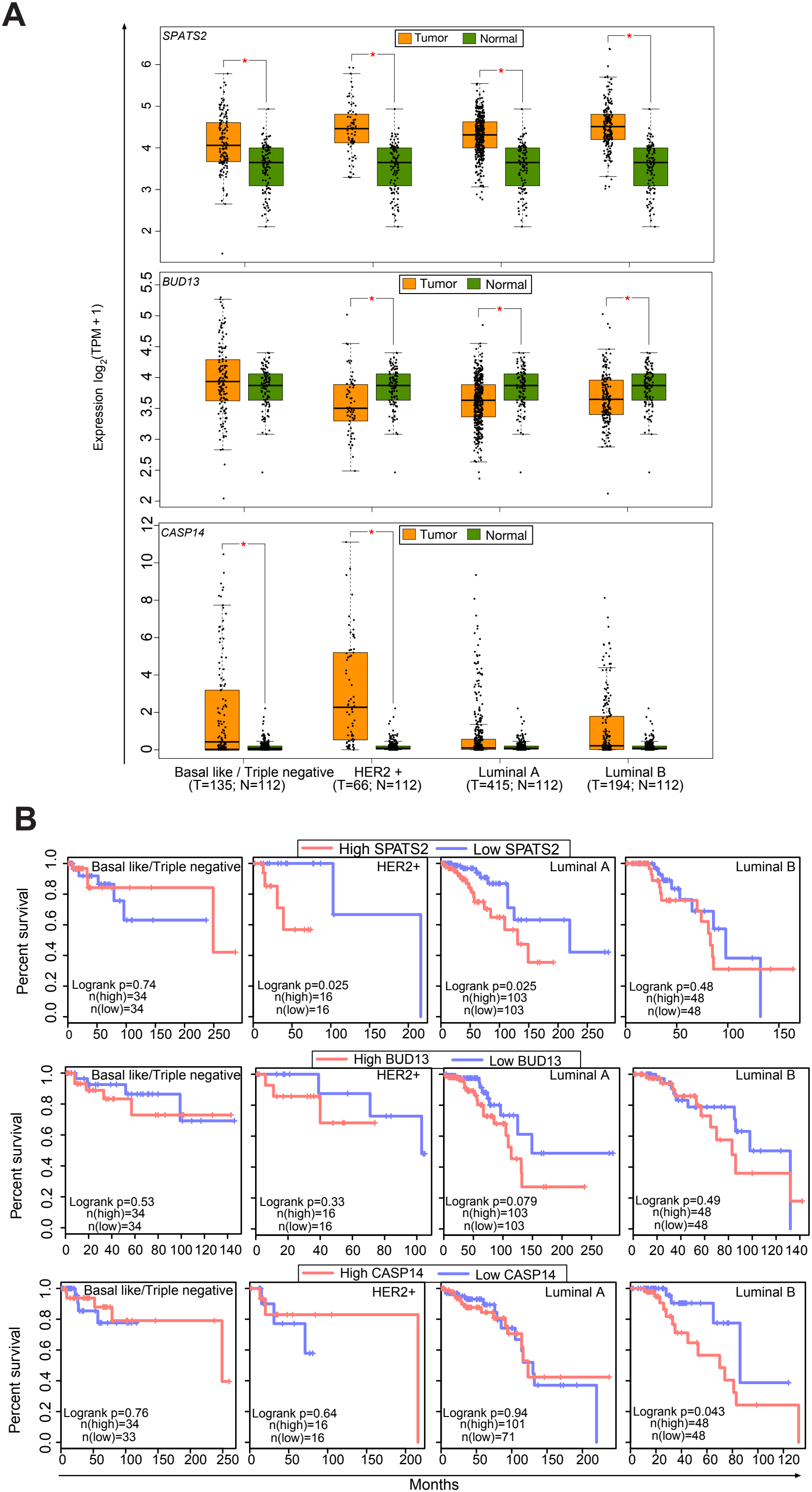
TCGA-based expression and survival correlations. **(A)** Box plots indicating mRNA expression levels of SPATS2, BUD13, and CASP14 in tumor (tumor) and healthy control (normal) breast tissue-derived biopsies, stratified by molecular subtype. *, p ≤ 0.01. **(B)** Kaplan–Meier survival plots of breast cancer patients stratified by molecular subtype, comparing cohorts with high (top 25 %) versus low (bottom 25 %) expression of SPATS2, BUD13, and CASP14 in the indicated BC subtypes.

**Figure S4.**
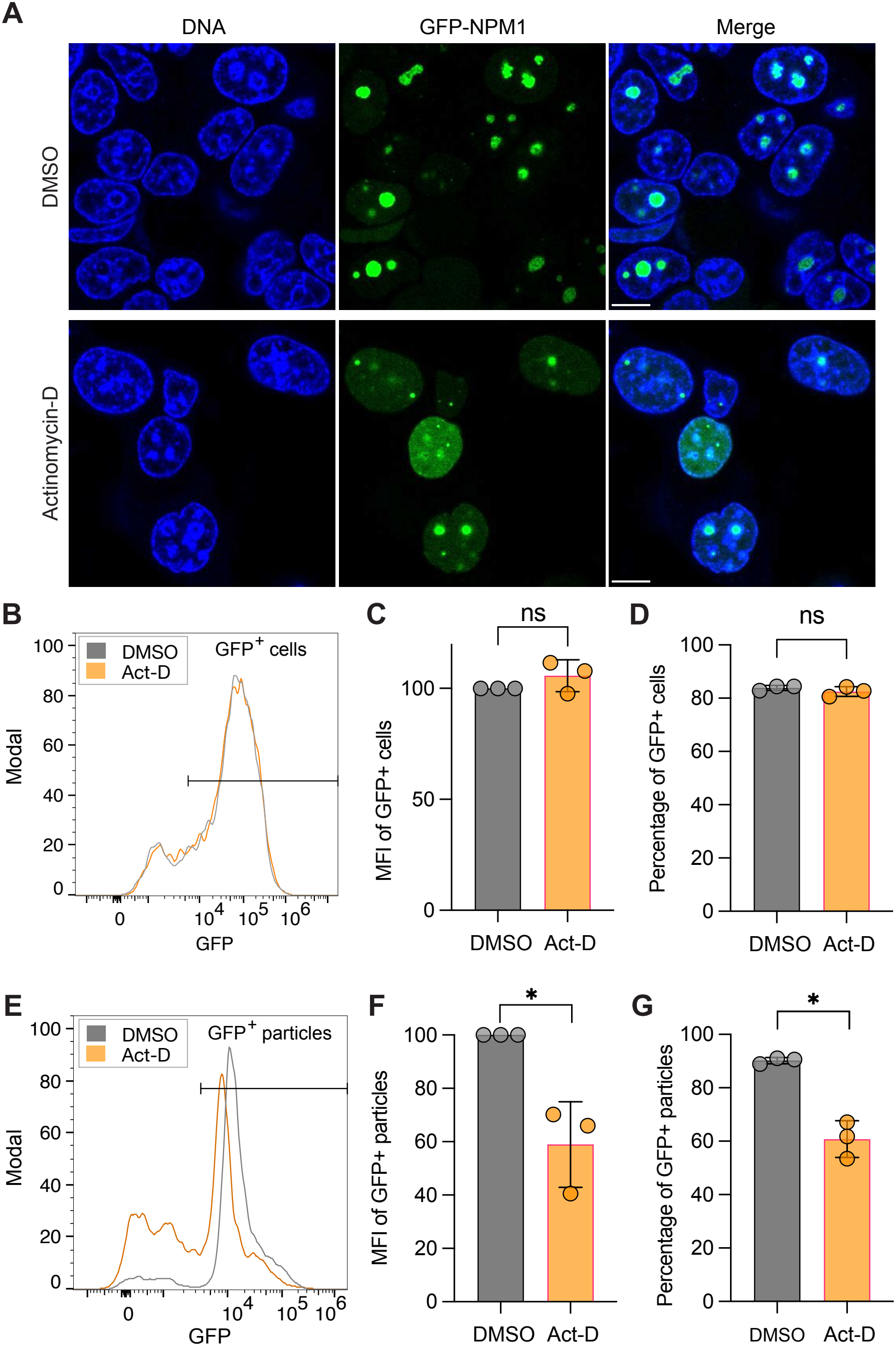
Nucleolar shuttling of NPM1 investigated by mn-FANoS. **(A)** Single-plane confocal micrographs of live GFP-NPM1 expressing MCF-7 cells, treated with DMSO (top) or 12 nM of Actinomycin D (bottom) for 16 h. Scale bars represent 10 µm. **(B)** Representative histograms indicating the percentage of GFP positive cells after 16 h treatment with either DMSO or 12 nM of Actinomycin D. **(C and D)** Quantification of GFP median fluorescence intensity (panel C) and percentage of GFP positive cells (panel D) of populations depicted in B. **(E)** Representative histograms indicating the percentage of GFP positive nucleolar particles, from cells treated as in panel A. **(F and G)** Quantification of GFP median fluorescence intensity (panel F) and percentage of GFP positive nucleolar particles (panel G) of populations depicted in E. Data points represent biological replicates, statistical analysis: unpaired Student’s t-test; *, p ≤ 0.05.

